# Bioelectronics with PIEZO1 channels in supported lipid bilayers differentiates between K^+^ and H^+^ conductivity

**DOI:** 10.64898/2026.12.23.776532

**Authors:** Sujung Kim, Sydnie Figuerres, David Thompson, Aleek Tekehyan, Elena D. Nosyreva, Goerge Luka, Heather Knights, Ruhma Syeda, Marco Rolandi

## Abstract

In biological systems, cells communicate with ionic currents mediated by ion channels embedded in the cell membrane. Bioelectronic devices that translate proton (H^+^) currents into electronic signals can measure specific ionic fluxes from ion channels when integrated in supported lipid bilayers. Whether mechanically activated cation channels such as PIEZO1 permeate H^+^ remains up to debate. Here, we integrate purified PIEZO1 channels in a supported lipid bilayer onto proton selective Pd/PdH_x_ contacts and activate them with Yoda1. With transient and steady state measurements, equivalent circuit analysis, and H^+^ isotope effect measurements we propose that K^+^ and H^+^ contribute to the overall current flowing through the PIEZO1 channels. We compare bioelectronic device results with single channel patch clamp measurements and H^+^ isotope effect. These findings suggest that proton permeation occurs in PIEZO1 in parallel with the flow of other cations.

## Main

Cells communicate with transmembrane proteins and ion channels that act as selective filters controlling ion flow across the cell membrane.^1^ These communications often outperform conventional electronics in efficiency, regulation, and specificity.^2,3^ Although Na^+^, K^+^, and Cl^−^ are the most abundant physiological ions, proton (H^+^) currents and concentration gradients drive vital processes, such as mitochondrial oxidative phosphorylation,^4,5^ light-driven H^+^ pumping by archaeal bacteriorhodopsins,^6^ dinoflagellate bioluminescence,^7^ bacterial flagellar propulsion,^8^ cellular pH regulation by voltage-gated H^+^ channels,^9,10^ and gramicidin antibiotic action.^11^ To translate these ionic signals into electrical readouts ion channels can be integrated in bioelectronic devices.^1,12^ These include ATPase-powered metal oxide semiconductors,^13^ carbon nanotube and silicon nanowire pH sensors,^14-16^ two-dimensional transistors with gramicidin,^17^ organic electrochemical devices with membrane channels,^18,19^ and H^+^-selective bioelectronic devices integrating gramicidin and alamethicin,^20^ light-sensitive rhodopsins,^21,22^ and DNA nanopores.^23^

Expanding these devices to mechanically activated channels initiate a pathway toward force-actuated bioelectronics. PIEZO1 channel is a mechanically activated, non-selective cation channel.^24^ and acts as a mechanosensor involved in diverse biological processes such as blood pressure regulation,^25^ vascular shear-stress sensing and embryonic vessel development,^26,27^ malaria protection,^28^ macrophage phagocytosis and red blood cell homeostasis,^29,30^ and age-related decline in progenitor cell function within stiffening brain tissue.^31^ PIEZO1 is permeable to alkali ions like Na^+^, K^+^, and Li^+^, divalent cations such as Ca^2+^, Mg^2+^ and Ba^2+^, and large monovalent organic cations such as TMA^+^ and tetraethylammonium (TEA^+^).^32^ To the best of our knowledge, indication that H^+^ permeates through PIEZO1 channel has not been established. Conventional electrical recordings, such as patch clamp, measure the total ionic current and cannot directly separate H^+^ flow from other cationic flow in mixed solutions. Therefore, identifying H^+^ currents from other cationic currents requires substituting physiological cations with bulky and typically impermeant organic cations including tetramethylammonium (TMA^+^) or N-methyl-D-glucamine (NMDG^+^).^33,34^ This strategy of ion-substitution is difficult to implement in PIEZO1 because of extracellular protonation by reducing pH stabilizes inactivation (a non-conducting state) and reduces PIEZO1 conductivity ^35,36 32^. Here, we integrate purified PIEZO1 channels in supported lipid bilayers (SLB) and H^+^ selective Pd/PdH_x_ contacts in physiological conditions (Fig. 1A). We propose that by analyzing transient and steady state current (I_Pd_) response with an equivalent circuit and proton isotope effect, we can differentiate between K^+^ and H^+^ conductivity of the PIEZO1 channel.

**Fig. 1.**
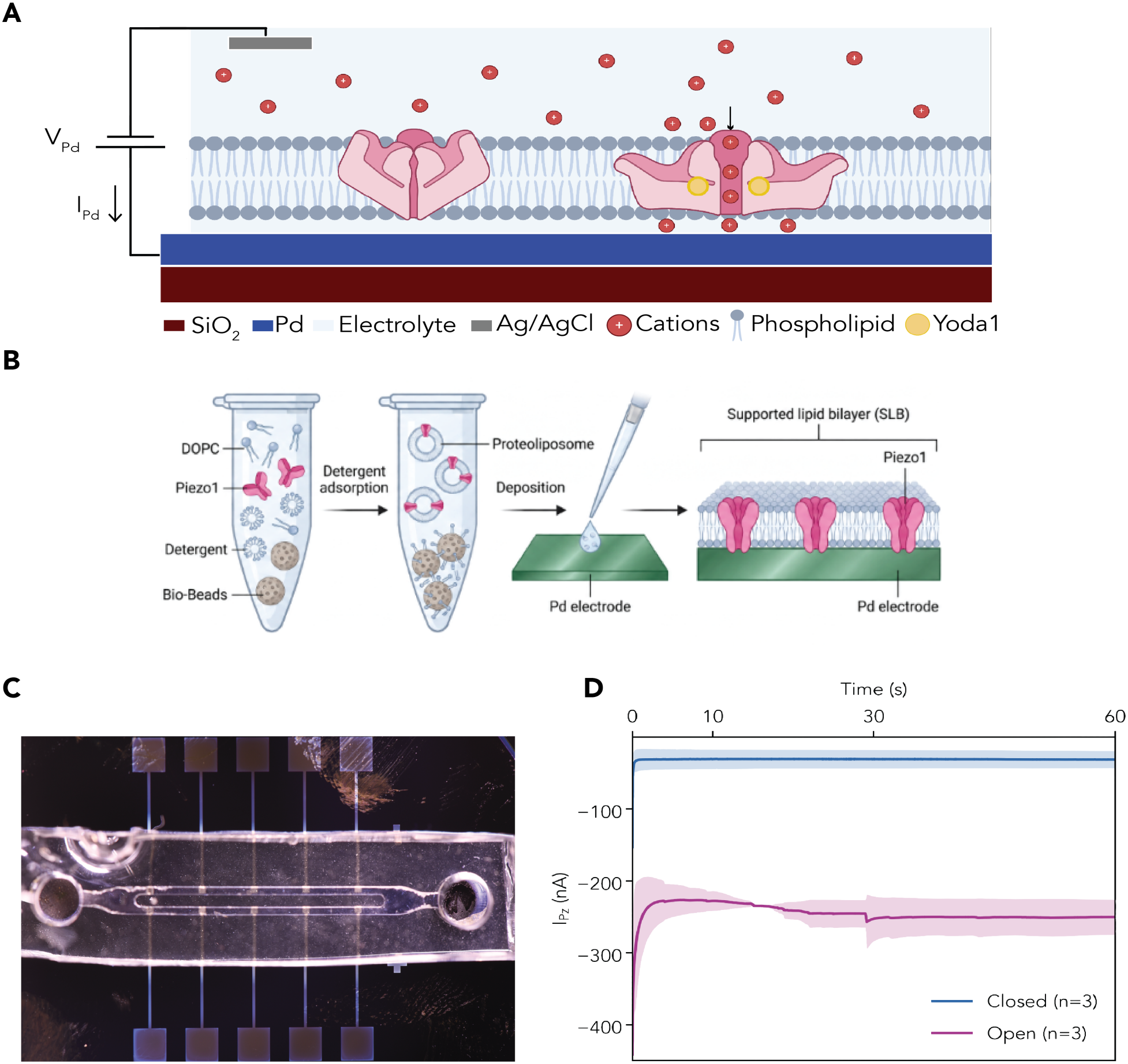
A Pd protonic electrode records ionic current through PIEZO1 channels reconstituted in a supported lipid bilayer. (**A**) Schematic of the bioelectronic device that enables protonic current through PIEZO1 channel. PIEZO1 is closed and in a non-conductive state as reconstituted in the SLB. Addition of PIEZO1 specific agonist Yoda1 activates the channel and opens it to ion flux. Arrows indicate cation flux through the pores to the Pd surface. (**B**) Schematics of reconstitution of purified PIEZO1 into SLB on Pd/PdH_x_ bioelectronic device. (**C**) photograph of the device with lithographically defined Pd contacts and a PDMS microfluidic channel designed to contain the solution. (**D**) Chronoamperometry at the Pd electrode under applied V_Pd_ = – 400 mV vs Ag/AgCl for non-conductive closed PIEZO1 (blue, *n* = 3) and by 25 µM Yoda1 induced channel activity (magenta, *n* = 3). Lines represent the mean and shaded bands the standard deviation (SD).

### Bioelectronic integration for measuring ion flux through purified PIEZO1 channel

We integrate purified PIEZO1 ion channels in a supported lipid bilayer (SLB) (see Materials and Methods for detail) with Pd contacts and measure the ion conductivity of the channels (Fig. 1A). The PDMS microfluidics as part of the bioelectronic device contains a physiological electrolyte buffer solution (10 mM HEPES with 100 mM KCl at pH 7.4, K-HEPES) that maintains the channels function (Fig. 1B). A potential difference between the Pd working electrode and the Ag/AgCl counter/reference electrode, (V_Pd_), drives the ions in solution to move between the two electrodes (Fig. 1C). This movement results in a measurable current (I_Pd_) at the Pd contact when the contact is not insulated by the SLB (Fig. S1). When the SLB is functionalized with PIEZO1, I_Pd_ measured the opening and closing of the PIEZO1 ion channels. When PIEZO1 is not mechanically or chemically perturbed, I_Pd_ is approximately ten times smaller than with Yoda1, a small molecule PIEZO1 agonist^37-39^, which activates and induces the channel openings (Fig. 1C). This result confirms functional integration of the PIEZO1 channels in the bioelectronic device to measure I_Pd_ as ionic currents through the PIEZO1 channels. This current is also consistent with our prior findings with gramicidin, alamethicin, bacteriorhodopsin, and DNA.^40-42^

### Purified PIEZO1-SLB

To purify functional protein, PIEZO1-FLAG-tag construct was overexpressed in HEK cells, followed by affinity-tag purification.^43^ A single prominent protein band with a molecular weight of ∼250 kDa confirmed the identity and homogeneity of the protein consistent with PIEZO1 (Fig. 2C).^44^ This purified PIEZO1 sample was reconstituted into DOPC liposomes to assess channel orientation preference such that extracellular side of the protein matching the native state or vice versa and subsequent electrochemical behavior in Pd contacts. To characterize the homogenous population of DOPC liposome vesicles, we performed dynamic light scattering (DLS). According to DLS results, the diameter of DOPC liposome vesicles is 387 nm (Fig. 2B), which is large enough to reconstitute PIEZO1 channels.^45^ We then incubated reconstituted PIEZO1-SLB on Pd/PdH_x_ device for further characterization (see Materials and Methods). To verify that PIEZO1 retains its native structure after reconstitution on Pd, we imaged the PIEZO1-SLB directly in H_2_O K-HEPES with Atomic Force Microscopy (AFM). High magnification AFM phase images resolve individual three-blade PIEZO1 trimers embedded in the SLB (Fig. 2C), consistent with prior observations.^46^ Normalized radial summation around the particle radius of 45 nm highlights three peaks separated by ∼120° with 3-fold symmetry as expected from the PIEZO1 trimer structure (Fig. 2D).^46^

**Fig. 2.**
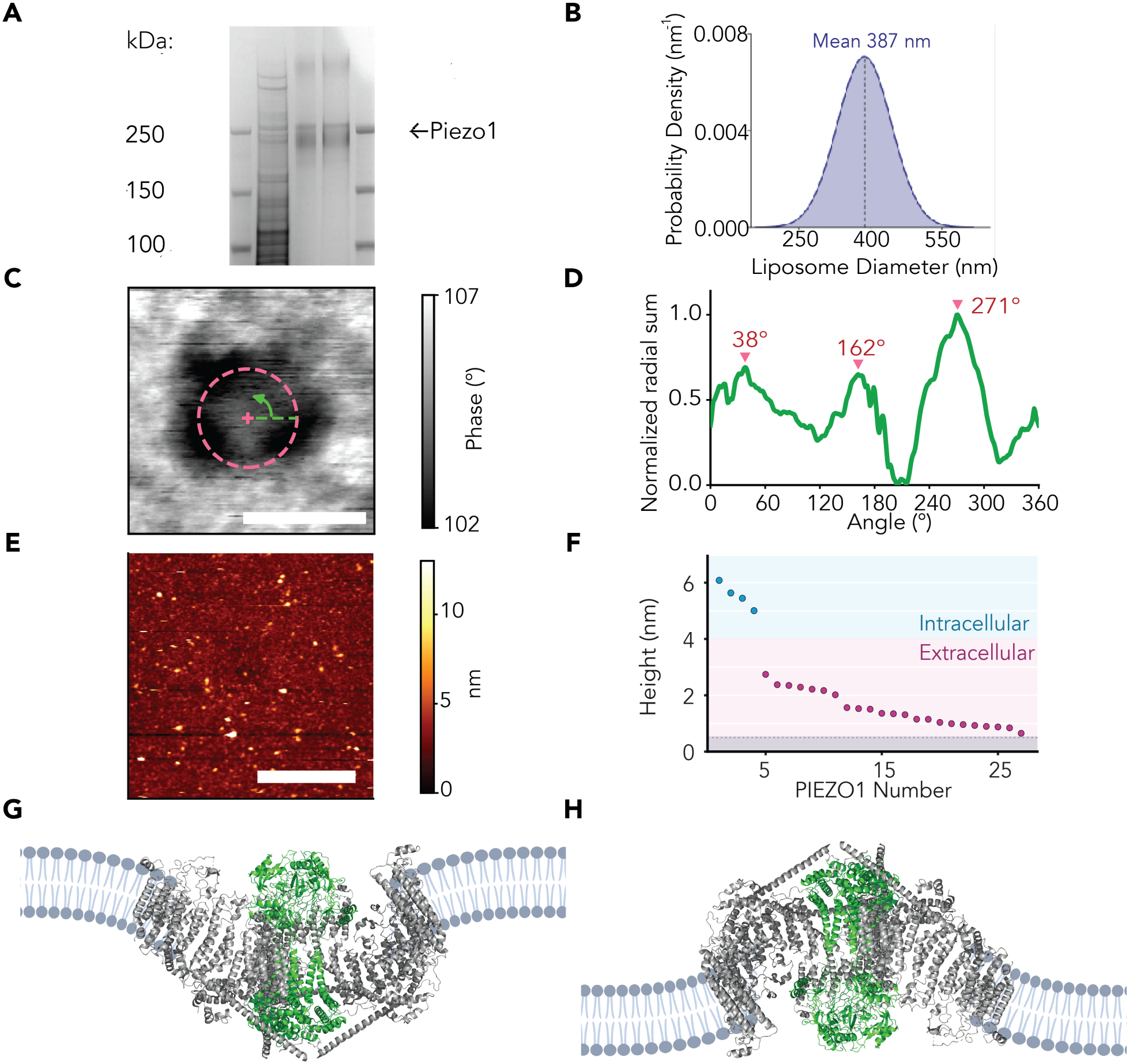
Purified PIEZO1 reconstitutes into SLB with extracellular side predominantly facing the bulk solution. (**A**) Purified Piezo1 separated on Bis-Tris denaturing gel and visualized by Coomassie staining (representative gel from *n* = 4 purifications). Lanes 1 and 5: molecular weight marker, Lane 2: before purification (applied sample to flag beads), Lane 3 and 4: Purified PIEZO1 (flag beads eluted protein). (**B**) Hydrodynamic diameter of DOPC liposome measured by dynamic light scattering (DLS). (**C**) In-fluid AFM phase image of a single PIEZO1 molecule in SLB (scale bar = 100 nm). (**D**) Normalized radial sum of the phase signal obtained from (**C**) against azimuthal angle, showing 3-fold symmetry of PIEZO1 trimer. (**E**) In-fluid AFM height profile of PIEZO1 in SLB. (**F**) Heights of PIEZO1 channels above the membrane in tallest rank order (*n* = 27 PIEZO1, scale bar = 2 µm). (**G, H**) Side view schematics of extracellular-facing PIEZO1 (**G**) and intracellular-facing PIEOZ1 (**H**).

Imaging of a broader area of the Pd contact confirms the presence of multiple PIEZO1 channels integrated in the SLB(Fig. 2E). The channels embedded in SLB membrane can lose their function because of steric pinning, frictional immobilization due to proximity to the substrate.^47^ Thus, we predict that only the extracellular-facing PIEZO1 channels contribute significantly to I_Pd_ (Fig 1C). Our preparation results in predominant channel orientation with the extracellular side facing the solution and the intracellular side facing the Pd contact (6:1) (Fig. 2F). The height of the channels above the SLB discriminates the orientation due to its distinctive and unique curved blade geometry, when integrated in the SLB (Fig. 2 G, H). When in lipid bilayers, PIEZO 1 protrudes 0.15-1 nm above the SLB on the extracellular side (Fig. 2G) and 8-9 nm above the SLB on the intracellular side (Fig. 2H). ^46^ This extracellular dominance is consistent with prior studies.^46^ Thus, we predict that the extracellular-facing PIEZO1 channels density of 11.5/um^2^, which returns 2.875 × 10^6^ /electrode.

### Equivalent Circuit Model

To evaluate ion flux through PIEZO1 channels integrated with our bioelectronic device (Fig. 3A), we modeled the ion transport characteristics with electronic circuit (Fig. 3B). This circuit has five elements. From top to bottom in the schematic: the Ag/AgCl reference electrode, the bulk electrolyte solution, PIEZO1 channels embedded in the SLB, the interstitial layer, and the Pd/PdH_x_ electrode (Fig. 3B). For the, Ag/AgCl reference electrodes ^48^ we performed Electrochemical Impedance Spectroscopy (EIS) to confirm their behavior as an RC element (R_Ag/AgCl_ and C_Ag/AgCl_). We derived R_S_, the solution resistance, using the theoretical conductivity of the 10 mM HEPES 100 mM KCl solution, then scaled the resistance to reflect dimensions of the microfluidic channel. We modeled the SLB with integrated PIEZO1 ion channels following the Hodkin-Huxley model.^49^ The membrane is described by a capacitive element, C_M_, in parallel with a leak conductance, G_M_.^49^ An equilibrium potential (E_M_) is the Nerst potential resulting from ion accumulation in the interstitial layer (IL). The interstitial layer (IL, see Fig. 3A) is the aqueous layer located between the SLB and the Pd electrode.^57,68^ G_PZ_ is the variable conductance of the PIEZO1 channels. G_PZ_ has two distinctive values when the channels are open and closed.^51^ G_PZ_ is in series with the Nernst potential, E_PZ_, that accounts for the potential difference between the bulk solution and interstitial layer due to ionic concentration difference. The resistance of the solution contained here is negligible as the area of the electrode is far greater than the layer thickness. We model the Pd electrode-electrolyte interface here as a parallel RC circuit (R_Pd_ and C_Pd_).^68^

**Fig. 3.**
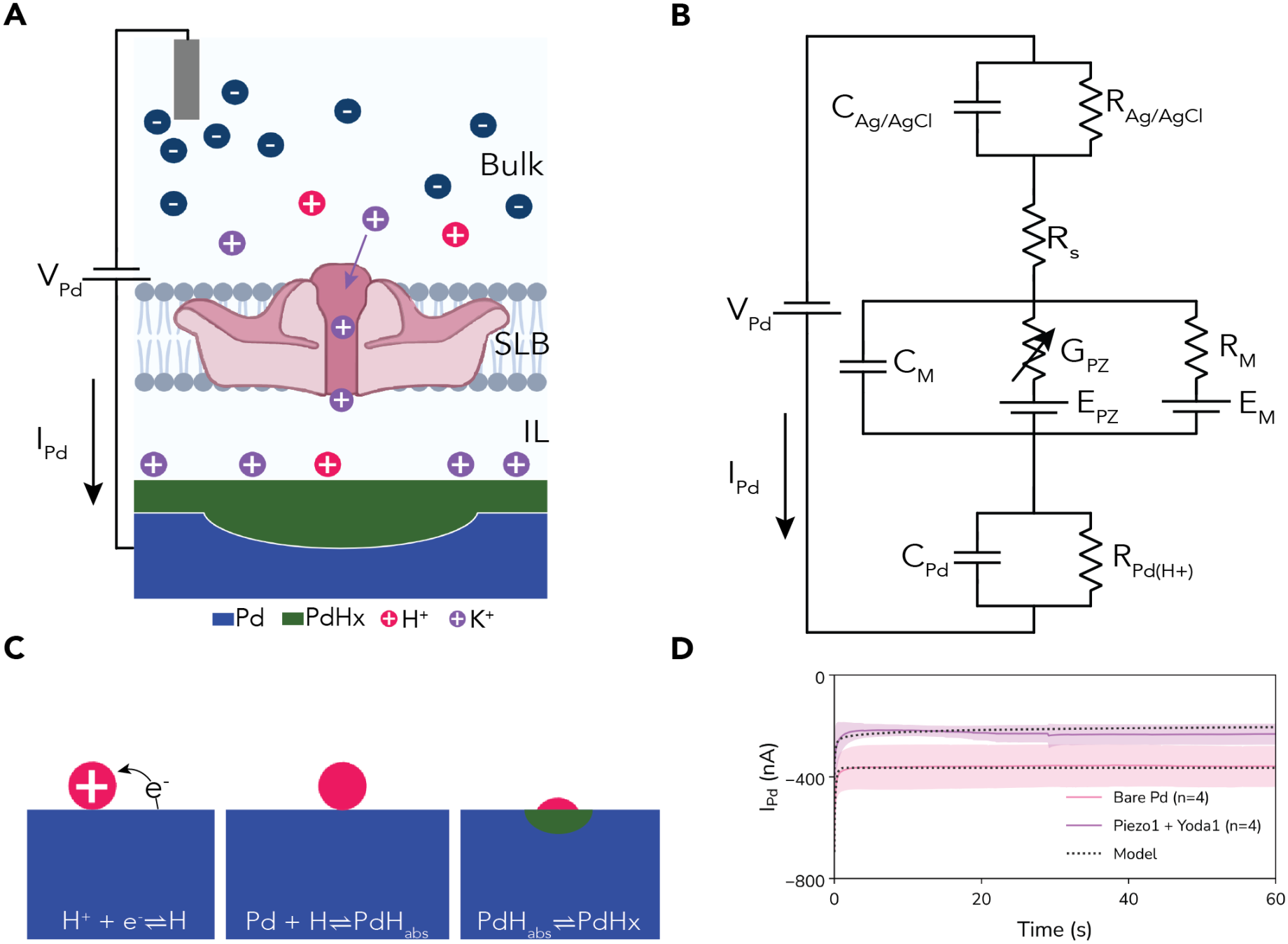
Equivalent-circuit model describes how proton reduction at the Pd electrode converts PIEZO1-mediated ion flux into electronic current. (**A**) Schematic of the ionic and electrochemical processes. (**B**) Equivalent circuit of the device and cation conduction through PIEZO1 channel. V_Pd_, is applied voltage, C_Ag/AgCl_ and R_Ag/AgCl_ are capacitance and resistance of the Ag/AgCl electrode, R_s_ is solution resistance, C_M_, G_M_, and E_M_ are capacitance, conductance, and Nernst potential of membrane, G_PZ_ and E_PZ_ represent macroscopic PIEZO1 channel conductance and Nernst potential, and C_Pd_ is double-layer capacitance of the Pd/interstitial layer interface. R_Pd(H+)_ is resistance for H^+^ reduction to PdHx. (**C**) Schematics of the electrode interface and proton reduction process on bare Pd. (**D)** Measured current (solid lines represent mean and shaded bands show standard deviation) and model fits (dashed lines) with V_Pd_= -400 mV for bare Pd (*n* = 4) and reconstituted PIEZO1 in SLB stimulated with 25 µM Yoda1 (*n* = 3).

At the Pd-electrolyte interface, proton uptake transforms the Pd surface into PdHx through a multistep process (Fig. 3C).^50,51^ Upon contact with the electrode, a free proton gains an electron from the electrode surface and becomes absorbed hydrogen on the Pd surface, before diffusing into the lattice (eq. 1, 2). ^50,51^ Thus, each free proton that is eventually reduced and absorbed into the Pd accounts for a single electron, which we observe as measurable current, I_Pd_.

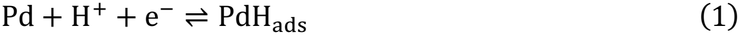

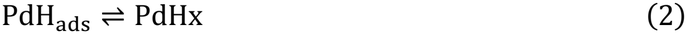

By characterizing the known variables of our model, we can fit our measured data to determine the bioelectronic ionic conductance of PIEZO1(G_PZ_). Using fixed RE values and solution resistance, we consecutively fit our model to I_Pd_ traces of bare Pd, SLB without PIEZO1, and PIEZO1 activated with Yoda1(Fig. 3D). From this fitting, we obtained the total conductance of the PIEZO1 channels integrated in the Pd bioelectronic device to be G_PZ_ = 706 nS. These models yielded a fit error of 1.4% for bare Pd electrodes and 4.6% for PIEZO1 activated with Yoda1, indicating that our model is a reasonable representation of the physical phenomena.

With G_PZ_ established, attempt to distinguish cation conductance through PIEZO1 in our system. We do so with two parallel paths for K^+^ and H^+^. These paths are described the respective conductance, G_K+_+ G_H+_ conductance, in series with the equilibrium potentials, E_K+_ and E_H+_(Fig 4C). We then analyze separately the transient component of I_Pd_ and the steady state component. During then initial transient when V_Pd_ is turned on, I_Pd_ decays exponentially because K^+^ cannot enter the Pd contact and accumulate in the IL effectively charging the capacitor C_Pd_ (Fig. 4A). During this transient, I_Pd_ has both K^+^ and H^+^ components. Therefore, we can use I_Pd_ in the transient regime to derive G_PZ_=G_K+_+ G_H+_. Eventually, I_Pd_ reaches steady state behavior. We hypothesize that in steady state the increase in [K^+^] in the IL results in the equilibrium potential, E_K+_, to be equal to the potential across the membrane, V_M_.^72^ As a result, the K^+^ component of I_Pd_ is effectively negligeable. On the other hand, H^+^ are still able to cross the Pd/PdH_x_ interface and E_H+_ is only affected by the electrostatic component of E_K+_ not [K^+^]. Therefore, G_PZ_= G_H+_ when calculated from I_Pd_ in the steady state(Fig. 4B). When then analyze these two regimes to separate the G_K+_ and G_H+_ components(Fig. 4E). Conventionally, a transient signal is considered to reach steady state at 99.3% of its final value, or at t = 5τ, where τ is the system’s time constant. Based on this value, we segment the regimes at 5τ = 2.55 s, and deduce time constant, τ = 510 ms. We describe this the conductance current relationship according to Ohm’s law (eq. 3):

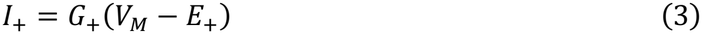

for both respective cations. We use a least-squares optimizer to fit our measured data, which yielded bioelectronic conductance values G_K+_ = 362.3 nS and G_H+_ = 343.6 nS (Fig. 4F).

**Fig. 4.**
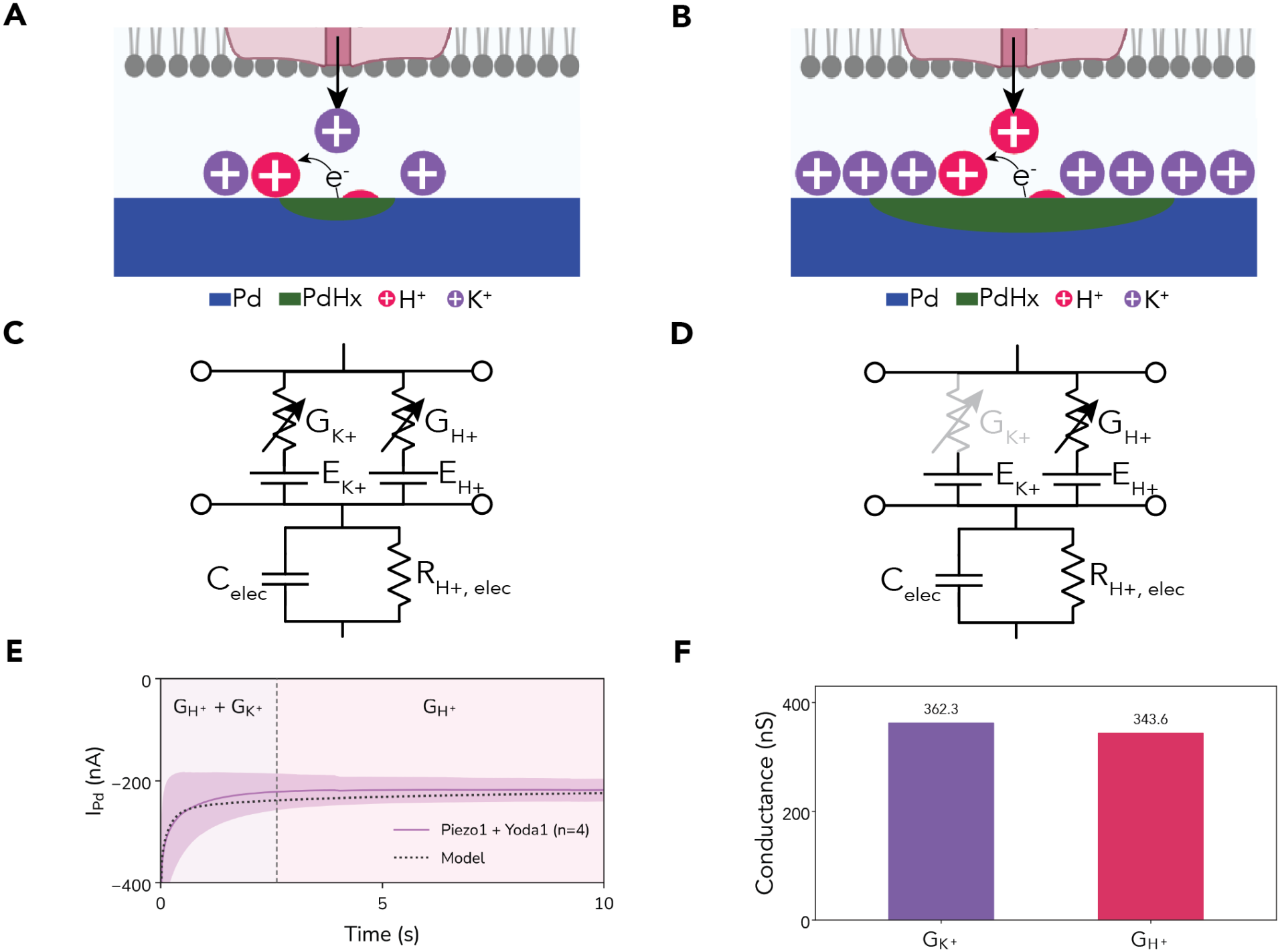
Saturation of the Pd double layer by K^+^ makes the steady state current a measure of proton flux. (**A, C**) Schematics (**A**) and Circuit diagram (**C**) of K^+^ and H^+^ conduction through PIEZO1 in transient regime, where both ions are responsible for the current measured in bioelectronic device. (**B, D**) Schematics (**B**) and Circuit diagram (**D**) of K^+^ and H^+^ conduction through PIEZO1 in steady-state regime, where K^+^ conduction is prohibited and H^+^ conduction alone is responsible for current. The charged double layer accepts no further K^+^(crossed symbol), and H^+^ reduction alone is responsible for the current. (**E**) Plot of I_Pd_ with V_Pd_ = – 400 mV, with the transient and steady state regimes into labeled as G_H_^+^ + G_K_^+^ and G_H_^+^ respectively. (**F**) Bar plot of G_H_^+^ and G_K_^+^ conductance values.

### H_2_O/D_2_O kinetic isotope effect support proton conduction through PIEZO1 channel

To further confirm that our equivalent circuit model can distinguish H+ and K+ conductance through PIEZO1 channel, we replaced H_2_O with D_2_O in the K-HEPES buffer solution (H_2_O K-HEPES and D_2_O K-HEPES). We performed stepped chronoamperometry when 25 µM Yoda1 was added on PIEZ1-SLB on Pd/PdHx bioelectronic device and compared the steady-state current at H_2_O K-HEPES against D_2_O K-HEPES. We recorded currents in H_2_O K-HEPES (I_Pd_(H_2_O)) and in D_2_O K-HEPES (I_Pd_ (D_2_O)) over 60 s duration at various V_Pd_ = –100 mV (0 to 60 s), –200 mV (60 to 120 s), and –400 mV (120 to 180 s) (Fig. 5A). Notice that the I_Pd_ is a bioelectronic current related to G_PZ_ (contributed by 2.875×10^6^ PIEZO1 channel pores).

**Fig. 5.**
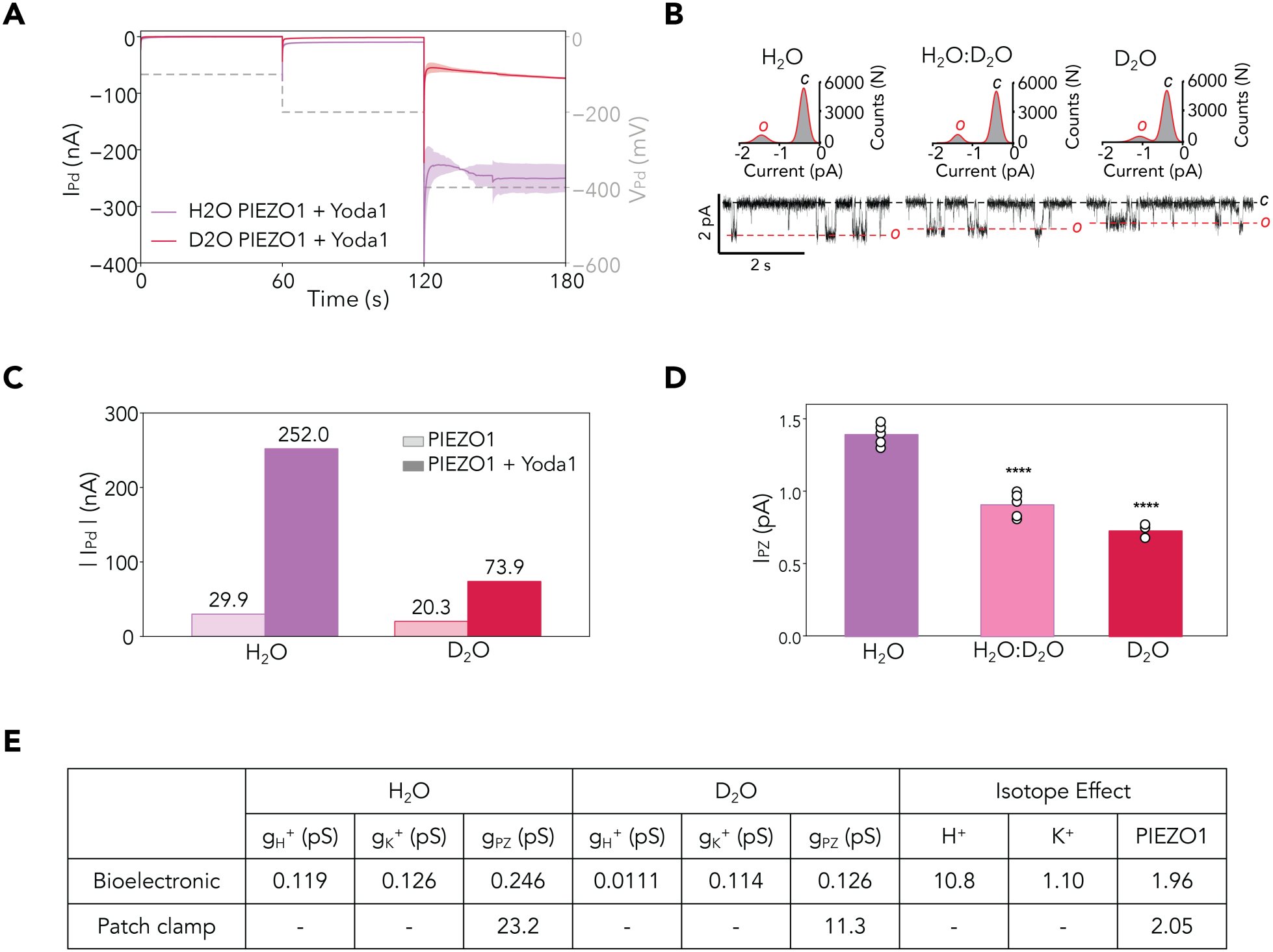
H_2_O/D_2_O kinetic isotope effects support proton conduction through PIEZO1 and a single-channel H^+^ and K^+^ conductivity. (**A**) Macroscopic stepped chronoamperometry with 25 µM Yoda1-activated PIEZO1-SLB in H_2_O K-HEPES (purple, *n* = 3) and in D_2_O K-HEPES (red, *n* = 3). Potentials were applied for 60 s at each step across V_Pd_ = –100 mV (0 to 60 s), –200 mV (60 to 120 s), and –400 mV (120 to 180 s). Solid lines represent mean current values and the shaded bands show SD. (**B**) Pressure-evoked (-30 mm Hg) single channel PIEZO1 current measured via cell-attached patch clamp recordings and respective all-point current-amplitude histograms. Pipette solution containing permeant ions 130 mM Na^+^ and 1 mM Ca^++^ in varying H_2_O:D_2_O ratios. (**C**) Bar plot of steady-state current, I_Pd_, in H_2_O K-HPEPS and D_2_O K-HEPES with 25 µM Yoda1 (PIEZO1+Yoda1) and without Yoda1 (PIEZO1) at V_Pd_ = – 400 mV. (**D**) Comparison of single-channel current measured from patch-clamp setup (I_PZ_) at indicated H_2_O:D_2_O ratios. Scatter plot bar graphs represent the mean current ± SD from individual experimental replicates (*n* = 5 for H_2_O and H_2_O:D_2_O, and *n* = 4 for D_2_O, with statistical significance *\*\*\*\** = *p* < 0.0001). (**E**) Table summarizing average variables and kinetic isotope effect in distinct experimental conditions (PIEZO1-SLB as Bioelectronic and PIEZO1 expressed in cells as Patch clamp).

Next, we tested whether the isotope effect of PIEZO1 holds true in a well-studied cellular system, and we measured single channel currents using cell-attached patch clamp electrophysiology. We recorded PIEZO1 currents (I_PZ_) across H_2_O:D_2_O volume ratio of 1:0 (pure H_2_O), 0:1 (pure D_2_O), and 1:1 i.e. I_PZ_ (H_2_O), I_PZ_ (D_2_O) and I_PZ_ (H_2_O: D_2_O) (Fig. 5B). The current I_Pd_ and I_PZ_ are in figure 5C and D. The kinetic isotope effect, KIE = I(H_2_O)/I(D_2_O), is the ratio of current increase in H_2_O-based electrolyte solution compared to D_2_O-based electrolyte solution. Isotope effect in patch clamp is 2.05, suggesting that the D_2_O environment slows down ion transport through PIEZO1 channel pore. In proton conducting channel, H^+^ traverse inside the channel pore via proton hopping, contributing to larger isotope effect.^52,53^ Compared to isotope effect of H^+^ in bulk water value of 1.4 - 1.5^54,55^, previously reported isotope effect in channels are voltage-gated Hv1 with 1.9,^52^ and influenza virus M2 with 2.^53,56^ Thus, the observed isotope effect of 2.05 exceeding bulk D_2_O viscosity suggests PIEZO1 can conduct H^+^.

According to proposed equivalent circuit model, we isolated the individual isotope effect of H^+^ and K^+^. Our equivalent circuit model introduced earlier enables us to study not only the steady-state behavior but also the transient behavior, providing the dynamics viewpoint in understanding the cationic current flow. We first fixed parameters for Ag/AgCl by running electrochemical impedance spectroscopy, then the Pd electrodes by running chronoamperometry, and then parameters related to SLB membrane also by running chronoamperometry in sequence. Finally, we fit the I_Pd_ with PIEZO1-SLB activated by 25 µM Yoda1 to fit G_H+_ and G_K+_, and E_H+_ and E_K+_. Since the fitted parameters G_H_^+^ and G _K_^+^ are conductance deriving from many channels integrated in the bioelectronic device, we derive single channel conductivity g_PZ_, g_H+_, and g_K+_ by estimating the total number of PIEZO1 channels in the bioelectronic device from the density observed with AFM (Fig2. F). This total number of channels is approximately 3±1×10^6^. The resulting H^+^ and K^+^ single-channel conductivity measured using bioelectronic device are in table in figure 5E.

We noticed that g_PZ_(bioelectronic) derived from bioelectronic method is approximately two orders of magnitude lower than g_PZ_(patch clamp). Reported cationic conduction in PIEZO1 is 25-45 pS depending on experimental conditions.^57,58^ For lack of better estimate, we derived g_PZ_(bioelectronic) assuming that all the PIEZO1 channels are open all the time when activated with Yoda1. We know this is not entirely accurate from our single cell data and prior results.^37^ In addition, this is the first time that PIEZO1 channels integrated in SLB are activated with Yoda1 on a Pd contacts. We do not know whether this system impedes opening of the channel due to interaction with the Pd contact, or availability of the Yoda 1 binding sites. Furthermore, our AFM data set is limited, and we may have grossly overestimated the total number of channels on the Pd contact. Finally, our circuit model includes many assumptions required to simplify an extremely complex system, therefore it may also introduce significant errors in addition to the fit. Given all these factors, which can be further clarified in future work further studying the PIEZO1-SLB/Pd interface, our g_PZ_(bioelectronic) measured for PIEZO1 with the Pd/PdH_x_ contact can be considered not unreasonable lower bound.

Nonetheless, given that g_H_^+^ and g_K_^+^ were acquired using the same methodology, while their absolute values have room from improvement, their ratio may contain some interesting information that warrants further speculation regarding the PIEZO1 conductivity of H^+^ and K^+^. We observe that the conductivity of PIEZO1 for the H^+^ and K^+^ are remarkably similar. This result is not in contrast with the current through the PIEZO1 channel is dominated by larger ions such as K^+^ and Na^+^. The current measured in electrophysiological measurements is a combination of g and [K^+^] than [H^+^] in physiological conditions. Therefore, it is likely that K^+^ current still dominates the ionic current observed through PIEZO1. To confirm our conjecture, KIE_PZ_^Pd^ = 1.96 measured with the bioelectronic device using bioelectronic device, agrees well with KIE_PZ_ = 2.05 measured from patch clamp method. It is noteworthy to mention again that this isotope effect of 1.96 exceeds the bulk isotope effect of H^+^, suggesting that the ion conduction through PIEZO1 pore is likely involving hydrogen-bond or water-wire dynamics. KIE_K_^+Pd^ = 1.1 falls well within the reported isotope effect of K^+^, indicating that the isotope effect in K^+^ is governed by diffusion process, as expected. Most importantly, we estimate unprecedently high KIE_H_^+ Pd^ = 10.8 in single PIEZO1 channel. To be specific, this effect is more than 5 times larger than in Hv1 channel and M2 channel, suggesting proton transport through PIEZO1 can be more efficient than previously reported proton channels. This result indicates our bioelectronic device platform may be able to separate the components of H^+^ and K^+^ in the overall PIEZO1 conductance.

## Conclusions

We introduce proton-conductive Pd/PdH_x_ bioelectronic device with PIEZO1 channels integrated in supported lipid bilayers as a platform to differentiate H^+^ and cation conductivity of PIEZO1. By separating capacitive K^+^ double-layer charging from faradaic H^+^ reduction into PdH_x_, we resolved comparable bioelectronic conductivity for H^+^ (0.119 pS) and K^+^ (0.126 pS) through Yoda1-activated PIEZO1 channels in H_2_O K-HEPES. In this framework, the Pd/PdH_x_ interface acts as a proton-selective filter. Such selectivity enables distinction of proton conduction from other cations, otherwise unachievable through conventional lipid bilayers or patch-clamp experiment. We further confirmed proton permeation through PIEZO1 by H_2_O/D_2_O kinetic isotope effect, where bioelectronic isotope effect (KIE_PZ_^Pd^ = 1.96) agreed well with a patch clamp isotope effect (KIE_PZ_ = 2.05). According to our circuit model, isolated isotope effect for K^+^ and H^+^ were KIE_K_^+Pd^ = 1.1 and KIE_H_^+Pd^ = 10.8. The resulting isotope effect in proton indicates that PIEZO1 can permeate proton along with other cations. Thus, this bioelectronic platform provides a platform towards uncovering proton transport across non-selective cation channels and proton-permeating PIEZO1 bioelectronics serves as a foundation for engineering force-responsive bioelectronic applications.

## Materials and Methods

### Device fabrication

We fabricated bioelectronic devices with photolithography on SiO_2_ wafers. We defined a 100 μm thick PDMS microfluidic channel on each chip. Our Pd electrodes have a contact area of 0.25 mm^2^ (500 × 500 μm) and a thickness of 100 nm for significant. Pd was deposited on top of 5 nm Cr adhesion layer via electron beam evaporation. Each device has an electrical probe pad the is outside the microfluidic channel to avoid contact with the solution. We used oxygen plasma bonding (50 W for 20 s) to confine electrolyte on Pd electrodes within the microfluidic channel.

### Preparation of supported lipid bilayer

For liposome preparation, DOPC was dissolved with chloroform at a ratio of 25mg/mL and dried using a gentle stream of nitrogen gas and left in a desiccator overnight to remove any residual chloroform to form a dry lipid film. The film is rehydrated using 100mM KCl, 10mM HEPES (pH 7.4, adjusted with KOH) at a 1:1 ratio of DOPC weight: buffer volume. For measurements made with deuterated water (D2O), buffer was made with D2O instead of deionized water (DI water). All other measurements, buffer was made with DI water. The final solution is vortexed until homogenous and there is no remaining dry film. Using a large bath sonicator, DOPC is sonicated for a total of three hours at 30º C. Immediately following sonication, the resulting DOPC is extruded through a 1.0 µm polycarbonate membrane (Avanti Polar Lipids, A81411) thirty-one times. The membrane was replaced every tenth pass. Sizing of the liposomes was verified through DLS measurements, showing an average size of liposomes to be 386nm as seen in Fig. 1B.

### Cell culture and Protein purification

HEK293T cells with genomic deletion of Piezo1 (HEK293T^ΔP1^) were cultured in Dulbecco’s modified Eagle’s medium (DMEM) supplemented with 10% fetal bovine serum (FBS) and 1% penicillin/streptomycin (Gibco), and transfected with Piezo1-FLAG-tagged ires GFP construct. Cells were collected after 48 hours (1000rcf, 10min at room temp) from six confluent 500-cm^2^ dishes. The cells were incubated in a homogenizing buffer: 20 mM Tris-HCl (pH 8.0), 50 mM NaCl, 1 mM EGTA, 5 mM EDTA, 20 μg pepstatin, and a protease inhibitor cocktail for 15 min, then homogenized using a glass pulverizer and forced through a 27.5G needle ten times. After homogenization, the mixture was centrifuged at 4°C for 15 min at 3,500 rpm. The supernatant was collected and centrifuged at 4°C for 45 min at 53,000 rpm. A second centrifugation step was performed to wash the membrane pellet using the same conditions. The protein was extracted from the membrane pellet by using lysis buffer: 40 mM Tris-HCl (pH 7.4), 2% DDM, 1% CHAPS, 0.5% Asolectin, 5 mM βME, 2mM MgCl2 and 1x Halt Protease Inhibitor Cocktail. A portion of this applied sample was saved to run on the SDS page gel. The protein was purified by ANTI-FLAG M2 Affinity Gel (nvitrogen PIA36798). The resin was prepared in a batch mode, as per the user manual. The extracted protein was incubated with the resin overnight, with rotation at 4°C. The protein was eluted with 3×FLAG peptide in the elution buffer: 25 mM Hepes pH 7.3, 150 mM KCl, 5mM βME, 0.75 mM DDM, 1.5 mg/ml Flag peptide. Size exclusion column with 7kDa molecular wight cut off was used for buffer exchange and to remove excess peptides. The purified eluted protein (yield ∼ 300-350 ug) analyzed using SDS page gel electrophoresis (Fig 2, lanes 3 and 4).

### Proteoliposome preparation

To incorporate PIEZO1 into the liposome solution, we add 10% DDM (dodecyl-β-D-maltopyranoside) and allow the mixture to sit for thirty minutes. At a 1:4 molar ratio of Piezo1 to liposome, Piezo1 is added to the mixture and mixed. For 100 µL reconstitution solution, we added 80mg of Bio-Beads SM-2 absorbent (Bio-RAID) to the solution to absorb excess detergent from the reconstitution solution to prevent denaturing of the protein and proper SLB formation. Biobeads are prepared through an initial rinse with 99.9% methanol at 3000 rpm for thirty seconds for a total of three times. They are then rinsed again with DI water for a total of six times and left in the desiccator for thirty minutes. The biobeads go through rinsing with 100mM KCl, 10mM HEPES (pH 7.4) two times and stored in 4ºC until added to the reconstitution solution. To the solution, biobeads are slowly added over the course of two hours and left to shake overnight at 4ºC in an orbital shaker. The resulting detergent-free supernatant is collected for drop-casting in the well of the microfluidic channel and shaken overnight.

### AFM

We used an MFP-3D Infinity (Oxford Instrument) operating at AC Mode in-fluid at room temperature with BL-AC40TS (BioLever mini) cantilevers with spring constant of 0.09N/m, resonance frequency of 25 kHz in fluid. We prepared reconstituted PIEZO1-SLB and drop-casted on the PDMS channel on Pd/PdH_x_ device, and then incubated overnight in orbital shaker at 4°C. We removed PDMS channel manually from Pd/PdH*x* electrodes and gently rinsed the excessive reconstituted solution with H_2_O K-HEPES imaging buffer solution. The substrate was mounted in the fluid cell for imaging. We analyzed AFM images using a Python code created with the assistance of Claude.

### Electrical measurements

We used lithographically defined Pd electrodes as the working electrode (WE) and Ag/AgCl coated wire as the reference electrode (RE) to complete the circuit. We held the WE with V_Pd_=−400 mV vs RE to measure I_Pd_ with National Instruments PXIe-4143. We performed EIS measurements with an Autolab, recording impedance spectra in the frequency range between 0.1 Hz–100 kHz. An AC voltage of 0.01 V and a DC voltage of 0 V versus OCP (open circuit potential) were applied.

### Model and Fit

We first performed EIS on double Ag/AgCl RE on Pd/PdHx bioelectronic device to derive R_Ag/AgCl_ and C_Ag/AgCl_. Once we obtained the RE-related elements, they are fixed for the rest of the fitting. We then fitted bare Pd electrodes-related circuit elements (R_Pd_ and C_Pd_) using least-square fit, and we also fixed them for the rest of the fitting. We fit SLB data to obtain R_M_, E_M_ and C_M_, and finally fixed for the fitting of PIEZO1 + Yoda1. When fitting PIEZO1 + Yoda1, the G_PZ_ (or G_H_^+^ and H_K_^+^) and E_PZ_ (or E_H_^+^ and E_K_^+^) are three elements fitted for the results to derive single channel conductance G_PZ_ (G_H_^+^ and G_K_^+^). We used Python code generated with Claude for fitting. The code is available upon reasonable request from corresponding author.

### Cell culture and Patch Clamp Recordings

For cell attach electrophysiology experiments, HEK293T^ΔP^ cells were plated on Poly-D-lysine (Gibco) coated coverslips ∼20 h before transfection, in antibiotic-free medium. Transient transfection was performed using Lipofectamine 3000 (ThermoFisher, Waltham, MA) according to the manufacturer’s instructions. Cells were visualized using Nikon eclipse Ti2 microscope to perform cell-attached recording on Piezo1 expressing ires GFP cells using Axopatch 200B amplifier and Digidata 1550B digitizer (Molecular Devices). Currents were acquired with pClamp 10.7 at a sampling frequency of 10 kHz. Recording patch pipettes of borosilicate glass were pulled and fire-polished to a tip resistance of 4 to 6 MΩ, supplemented with Ag/AgCl electrode. The bath solution contained (in mM): 140 KCl, 10 HEPES, 1 MgCl_2_, 10 glucose, pH 7.3 (adjusted with KOH). The pipette solution contained (in mM): 130 NaCl, 5 KCl, 10 HEPES, 10 TEA-Cl, 1 CaCl_2_, 1 MgCl_2_, pH 7.3 (adjusted with NaOH). For isotope effect, pipette solution contained H2:D2O ratios either 1:0, 1:1, or 0:1. Mechanical stimulation was applied *via* recording pipette using a high-speed pressure clamp system (ALA Scientific Instruments). Single-channel events are shown as downward deflections representing inward current (extracellular to intracellular direction) at -60 mV and -30 mm Hg pressure. The single-channel data was analyzed using Clampfit 10.7. All-point current amplitude histograms of the single-channel data (∼20 second stretch) were constructed, and current amplitudes were extracted after fitting the Gaussian function to the data. Each data point is at least an average of 4 individual cell recordings and presented in bar graphs as Mean ± Standard Deviation. Unpaired two-tailed *t*-tests was used for comparison between the two groups where **** indicate p<0.0001.

