## Supplemental Figure 1 for "Bioelectronics with PIEZO1 channels in supported lipid bilayers differentiates between K^+^ and H^+^ conductivity"

*Corresponding authors. ruhma.syeda@utsouthwestern.edu and mrolandi@ucsc.edu

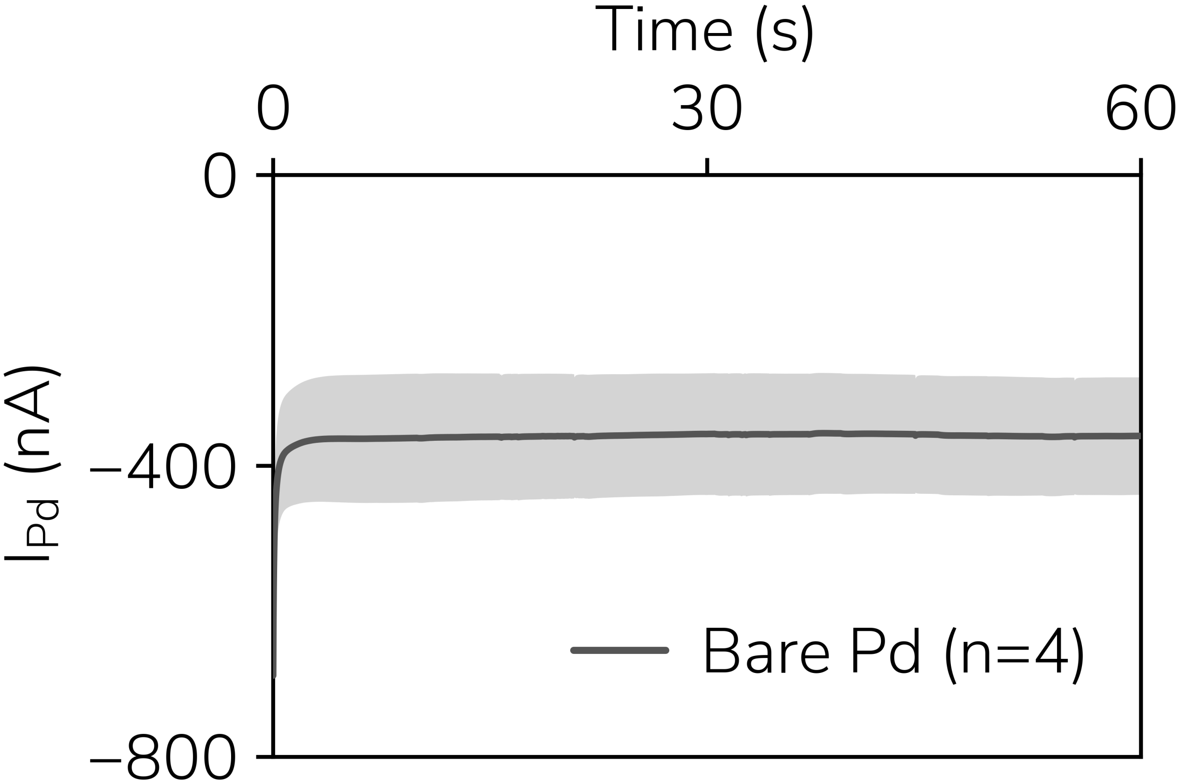


**Fig. S1 |** Chronoamperometry at the Pd electrode under applied $V_{Pd}$ = – 400 mV vs Ag/AgCl for Bare Pd electrode ($n$ = 4). Lines show the mean and shaded bands show the standard deviation (SD).
